# Encoding differences between left and right precentral gyrus in an individual with tetraplegia revealed by simultaneous neural control of two cursors

**DOI:** 10.64898/2026.12.09.769710

**Authors:** Maarten C. Ottenhoff, Ruixiang Li, Tsam Kiu Pun, Hadar Levi-Aharoni, Justin J. Jude, Shane Allcroft, Andrew Dempsey, Alexander Acosta, Bayardo Lacayo, Lucille A. Panagos, Ziv M. Williams, Daniel B. Rubin, Carlos Vargas-Irwin, Leigh R. Hochberg

## Abstract

Most human voluntary actions using the hands and arms involve simultaneous control of both upper limbs, yet it is unclear how this behavior is coordinated within and across the two cerebral hemispheres. It will be valuable to understand the hemispheric encoding of multi-limb behavior toward restoring intuitive, bimanual upper limb function with an intracortical brain-computer interface (iBCI). Here, we demonstrate how neuronal activity in the bilateral precentral gyri from a person with cervical spinal cord injury encodes attempted bimanual movements through simultaneous neural control of two cursors. Decoders calibrated on the motor non-dominant hemisphere resulted in equal success rate compared to using both hemispheres, whereas the motor-dominant hemisphere resulted in significantly less success. Further offline analysis reveals that effector-specific information is preferentially encoded in this participant’s non-dominant hemisphere recordings. Nevertheless, bilateral cortical recordings improve bimanual iBCI performance, forming the basis for restoration of bimanual upper limb functionality.

## Introduction

Humans effortlessly perform a range of complex bimanual arm and hand movements. An estimated two-thirds of daily arm movements involve both upper limbs.^1,2^ Although brain-computer interface (iBCI) technology has enabled people with tetraplegia to successfully gain unimanual control of assistive devices such as cursors^3,4^, (soft)-robot arms^5–9^ and spelling interfaces^10,11^, there have been few efforts to recover bimanual motor function.^12,13^ Most research involves microelectrode arrays (MEAs) placed unilaterally in the hand-knob area of the (motor-dominant) precentral gyrus, leaving electrophysiological recordings of bilateral networks coordinating both upper limbs underexplored.

Both contra- and ipsilateral limb representations are present in each precentral gyrus and form a neuroscientific basis to recover bimanual iBCI control.^14^ However, the relative strength of the representations - in terms of number of tuned channels recorded by implanted electrodes and modulation depth - is skewed towards the contralateral arm during bimanual movements.^15,16^ Moreover, the transition from unimanual to bimanual control (for example, pouring water in a glass on a table versus holding it), is accompanied by dynamic neural changes and representations reflecting participation of both limbs. Single neuron responses within one precentral gyrus during bimanual movements are not a linear summation of the discharge patterns seen during unimanual movements,^17–20^ and the single neuron responses may undergo several non-linear transformations.^20–23^ The precentral gyrus contains a mixed set of neurons with distinctive activity patterns during contralateral, ipsilateral, unimanual, bimanual and other behavioral conditions^16,17,19,24–27^, where the firing rate of some bimanually tuned neurons may change in proportion to the level of involvement of both upper limbs.^19^ Furthermore, individual neurons may change their preferred direction and modulation depth when switching between unimanual and bimanual movements, although the population vector may remain stable.^17,24,28,29^ Despite mixed and dynamic encoding, iBCIs have successfully demonstrated bimanual control using neural data recorded from unilaterally placed MEAs by collecting a substantial amount of calibration data to disentangle the left- and right-hand representations.^8,22^

The expected, strong neural representation of the contralateral arm suggests that having access to both hemispheres would support bimanual iBCI control. Studies in monkeys (covering Brodmann area 4 and 6) suggest highly similar ensemble activity for either hand in each hemisphere,^16,17,19,24–26,28^ although the human brain is generally believed to have more lateralized functions.^30,31^ Psychophysical models of handedness have identified different control strategies per hemisphere, also suggesting a level of lateralization.^32^ People with bilaterally placed MEAs or electrocorticographic (ECoG) electrodes have driven BCIs that control two robotic arms^13^, an exoskeleton^12,33^ or a typing interface.^34^ However, to manage the increasing number of degrees of freedom (DOF) inherent to bimanual tasks, either only a subset of the available DOF are controlled at any one time,^13^ or the control scheme was organized sequentially, continuously switching sides.^12^

Although bimanual iBCI studies have enabled people with tetraplegia to bimanually control assistive devices, all of them require a substantial amount of calibration data to train the decoders. Here, we leveraged two key advantages: we collect neural data from the bilateral precentral gyri and use a rapid calibration paradigm^35^ to diminish calibration times for a bimanual iBCI. By combining these, we enabled an iBCI-naive participant (designated as T18) with MEAs in the hand knob area of the left and right precentral gyrus to gain neural control of two cursors simultaneously on the first day of iBCI use. We directly compare iBCI performance using decoders calibrated on neural data from the left, right or both hemispheres. T18 gained bimanual cursor control using neural data exclusively recorded from his right (motor *non-*dominant) hemisphere, whereas this was not possible using neural data recorded from the left (motor-dominant) hemisphere. Finally, we characterize the observed differences between T18’s left and right hemisphere from a single electrode, latent space and computational similarity perspective.

## Results

We report on bimanual iBCI control collected over four research sessions with an iBCI participant with tetraplegia (T18) who had bilaterally placed microelectrode arrays (MEAs). Four 64-channel MEAs were placed in the hand knob area in the left (motor-dominant) precentral gyrus, and two MEAs in the hand knob area of the right (motor non-dominant) precentral gyrus (Fig.1a). Bimanual iBCI sessions started 23 days after the array implant surgery (trial day 23). T18 performed a bimanual grid task, in which T18 was instructed to move two cursors to the corresponding targets and hold them there for at least 300 ms at the same time under closed-loop neural control (Fig.1b,c). To control the cursors, T18 imagined holding a gaming joystick in each hand and attempted to produce the corresponding wrist movements to drive cursor movement. With his right (dominant) hand, T18 imagined holding the joystick using a power grip and with his left hand he imagined making a top five-finger pinch grip (holding the joystick between the tip of the thumb and all fingers from the top). iBCI control was acquired by training a single Kalman filter that decoded x and y velocities for both cursors using a rapid calibration paradigm.^35^ See methods, sTable 1 and sData 1 for details.

**Fig. 1.**
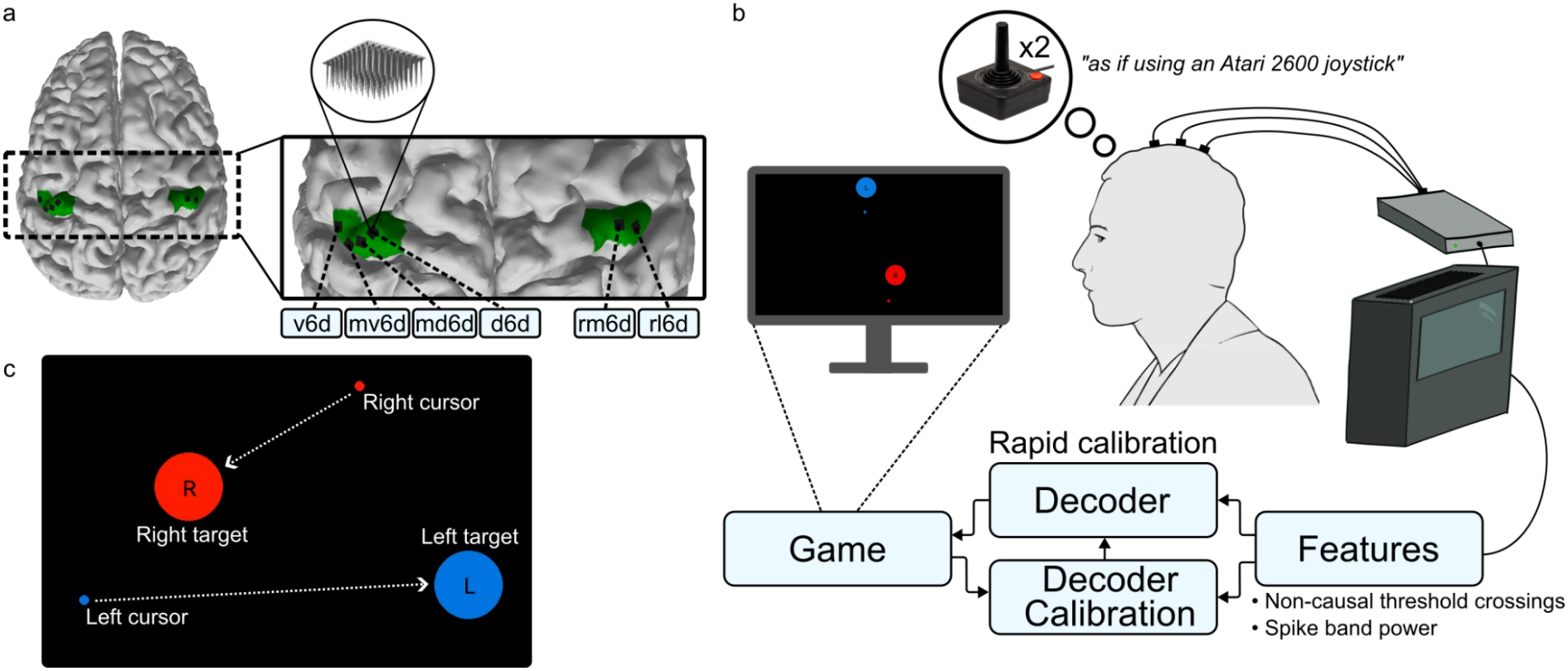
| Participant and experimental task. **a,** Four 64-channel microelectrode arrays were placed in the hand-knob area (green) of the left precentral gyrus and two 64-channel microelectrode arrays were placed in the hand-knob area of the right precentral gyrus. **b,** T18 imagined holding a gaming joystick in each hand and attempted to produce the corresponding wrist movements to simultaneously guide two cursors. With his right (motor-dominant) hand, T18 imagined holding the joystick with a hand (palmar) power grip and with his left hand a top five-finger pinch grip. **c,** Two targets (large circles; red for right target, blue for left target) were presented simultaneously at two locations per trial, chosen from random screen positions on an invisible grid. T18 was instructed to move the blue cursor with his left hand and the red cursor with his right hand, and to move both cursors at the same time to their corresponding targets. A trial was successful if T18 dwelled on both targets simultaneously for at least 300 ms within the 20 second trial duration (see methods for further task condition details). White labels and arrows were added to the figure, and not shown or used during sessions.

### Bilateral arrays enable simultaneous neural control of two cursors

#### Bimanual control on the first iBCI session

First, we evaluated whether bilaterally placed arrays enabled T18 to gain bimanual control on the first day of iBCI use, to assess whether access to the bilateral precentral gyri reduced the data demand to train neural decoders. On this day, we calibrated a new decoder every block using rapid calibration^35^, and no previously recorded calibration data was used. During the five bimanual blocks in the first session, T18 acquired both targets in more than 50% of the attempts in the second and fourth block (18.2%, 57.1%, 16.7%, 67.9% and 39.3% for bimanual block one to five, Fig.2a). Due to the nature of rapid calibration, the first few trials in each block showed high angular error (Fig.2b) and low success rate (Fig.2c). During the two blocks with >50% success rate on day one, the mean median angular errors were 53.9° ± 36.4° (mean, standard deviation), and 61.4° ± 35.6° (Fig.2d) and acquisition time was 14.4s ± 2.2s and 13.0s ± 2.3s, respectively (Fig.2e).

**Fig. 2.**
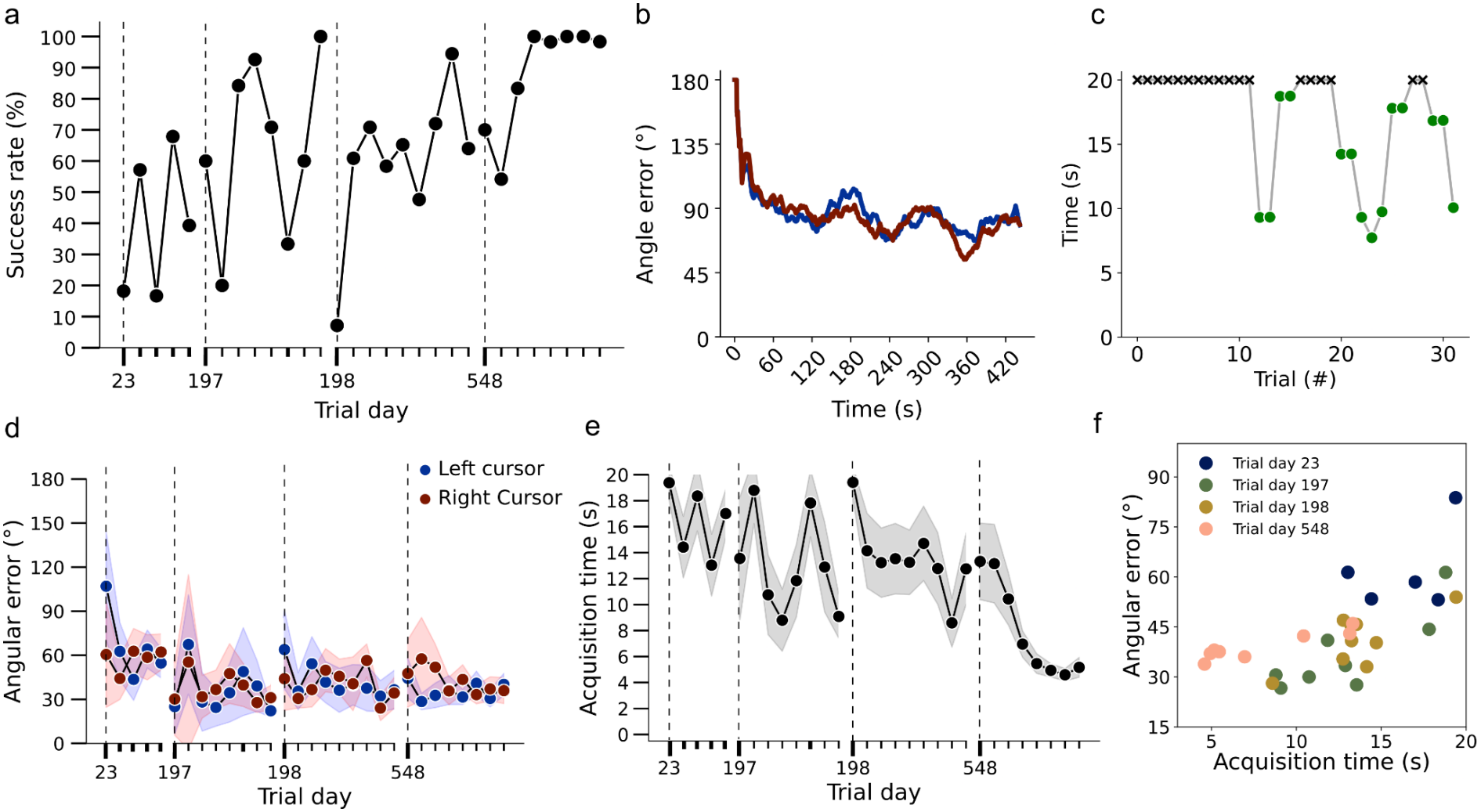
| Online bimanual cursor control performance. **a,** Success rate per block. Numbers on x-axes indicate the trial day and each data point is the mean success rate per block. Bold x-ticks are blocks that used rapid calibration, and regular x-ticks are blocks that used a static decoder calibrated on at most five previously recorded blocks within one trial day session. Dashed vertical lines and the breaks in the x-axis show the start of a new trial day. **b,** Raw angular error in an example rapid calibration block on the first day of iBCI use (trial day 23, block 4), highlighting decoder improvement as the block progresses. Note that the raw angular error in this panel is artificially higher than the angular error presented throughout this manuscript, because the raw angular error in this instance is calculated over a 3-second moving window that includes the dwell period and the transition to a new trial. This was necessary to visualize a continuous account of angular error within this panel. In panel (d) and any other reference to angular error in this manuscript these periods are excluded (see methods for details). **c,** Example improvement in trial acquisition time during the same block as (b). Black crosses indicate failed trials and green circles indicate successful trials. **d,** Mean angular error per block for left (blue) and right (red) cursor. For each trial, the median angular error over all samples between 200 ms after trial start to first contact of the correct target by either cursor is calculated, after which the mean over all median trial angular errors in a block is calculated to get the mean block angular error. Shaded area indicates 95% confidence interval. **e,** Mean acquisition time per block. Acquisition time was calculated from start of trial to the end of the dwell time or the 20 second trial time out, whichever came first. Lower acquisition time means that T18 was able to complete trials faster. Shaded area indicates 95% confidence interval. **f,** Performance as a function of the relationship between angular error and trial acquisition time. These metrics indicate how accurately (angular error) T18 can move the cursors to the target, and how fast he is able to do so (acquisition time). Performance improved in both accuracy and speed over sessions as we addressed several issues in our decoding pipeline, although some degree of learning and familiarity with neural control may also have contributed.

#### Improved bimanual cursor control

In three later sessions (trial day 197, 198, 548), we evaluated bimanual control by using rapid calibration in the first block of each session, followed by a decoder calibrated by data from at most five previous blocks recorded within the same session. Between trial day 23 and day 197, we addressed several issues in our decoding pipeline which resulted in improved control (although some degree of learning or increased familiarity with neural control may have also contributed). During 17 blocks recorded on trial day 197 and 198, T18 successfully acquired 62% ± 24% of the targets presented with a mean angular error of 39.1° ± 9.0° and acquisition time of 13.2s ± 3.1s (Fig.2a-d). Following these two session days, we addressed another set of decoding pipeline issues, motivating us to re-evaluate decoder performance (sData.2 for details). During 8 blocks recorded on trial day 548, the mean success rate was 88% ± 16%, reaching >98% for the last 5 blocks. Mean angular error was 29.5° ± 2.4° and acquisition time was 8.0s ± 3.5s. During the last session (trial day 548), the main contributor to an increased success rate compared to the previous session (trial day 198) was a decrease in acquisition time (Mann-Whitney U=64.0, n_1_=9, n_2_=8, *p*=0.006), while the angular error was similar (Mann-Whitney U=32.0, n_1_=9, n_2_=8, *p*=0.74, Fig.2f).

### Hemispheric differences in online bimanual cursor control

To evaluate the contribution of the MEAs in each hemisphere to cursor movements, we compared grid task performance using decoder models built from each hemisphere independently and together. All nine combinations between effector usage (unimanual-left hand, unimanual-right hand or bimanual) and hemisphere (decoder built from neural activity in the left motor-dominant hemisphere (DL), right non-dominant (NDR) hemisphere or both hemispheres) were run three times in separate sessions in randomized order.

For the unimanual tasks, we hypothesized that each cursor can be controlled with neural data from either hemisphere. Previous work suggests that the motor-dominant precentral gyrus encodes movements from either hand, although this less is clear for the non-dominant hemisphere.^8,21,22^ T18 successfully completed 98.3% of trials in all unimanual conditions and no differences in success rates were observed between hand or hemisphere (one-way ANOVA, F=0.527, *p*=0.752, Fig.3a). On the group level, there was a small, significant difference between the angular errors from the unimanual tasks (one-way ANOVA, F=3.38, *p*=0.039, Fig.3c), but post-hoc comparisons (Tukey’s HSD, *p*>0.05) did not reveal significant differences between any individual unimanual conditions. No significant difference was observed in acquisition time between the unimanual conditions on the group level (one-way ANOVA, F=1.35, *p*=0.311, Fig.3c, sTable 2). Thus, task performance was similar for unimanual tasks under neural control from either hemisphere. In other words, using either hand led to equal performance using neural data recorded from either hemisphere.

**Fig. 3.**
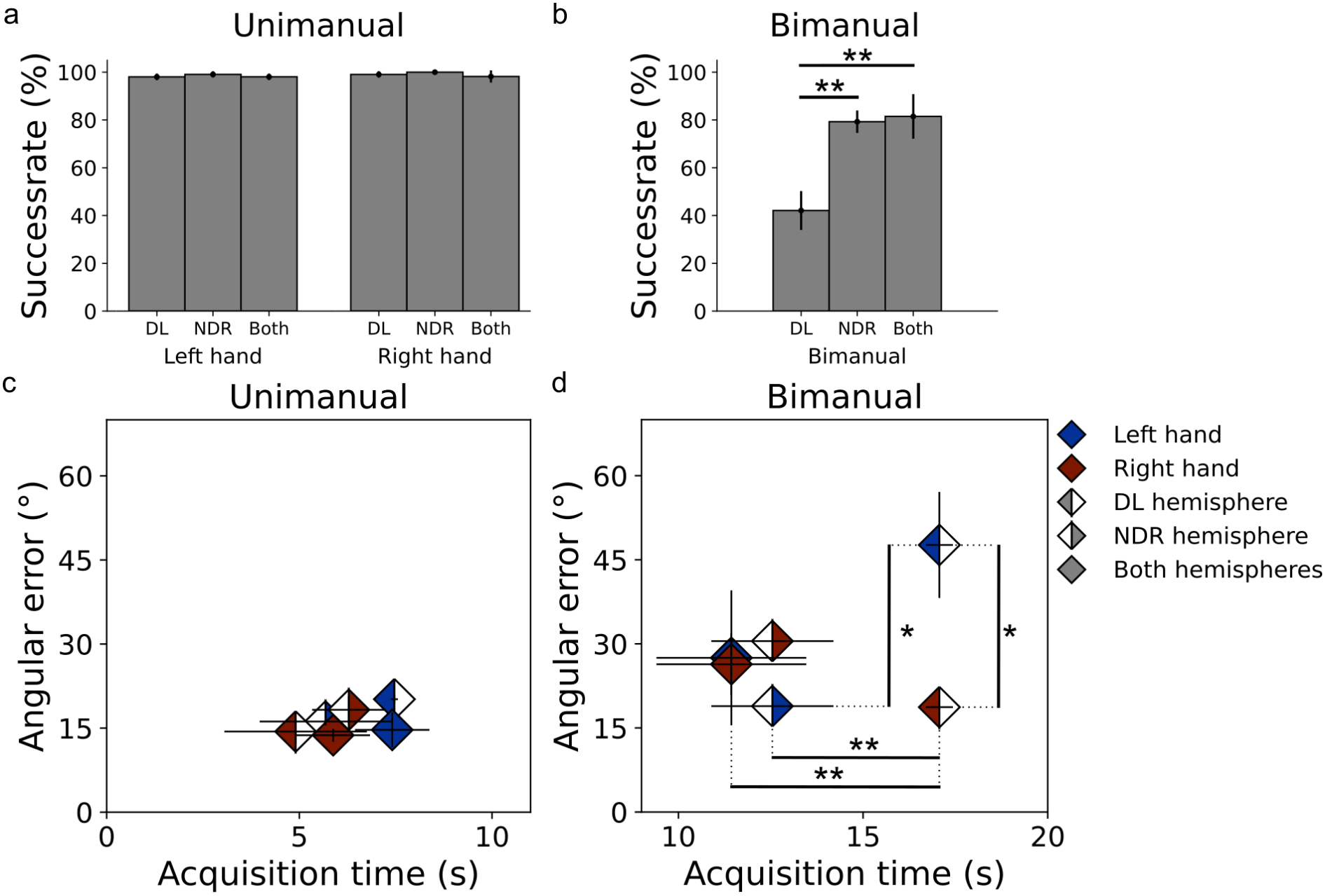
| Difference in cursor control per hemisphere. Decoder performance during unimanual and bimanual blocks using data from DL, NDR and both hemispheres. All panels show the average performance over three blocks per condition, recorded in three sessions in randomized block order. Each diamond in (c) represents a single block, while diamonds with the same side filled in (d) are the left and right cursor in the same blocks. Color represents whether the left (blue) or right (red) hand was used to calibrate the decoder. Black bars and stars indicate significant differences (Tukey’s HSD, *: p<0.05, **: p<0.01). If no bar is shown, the difference was not significant. See sTable 2 and 3 for numbers. **a,** Mean success rate for each cursor during unimanual blocks. None of the six success rates were significantly different. Error bars indicate the standard deviation. **b,** Mean success rate during bimanual blocks. No difference between success rates was observed between the NDR and both hemisphere conditions. Using the DL hemisphere resulted in significantly lower success rate than the NDR and both hemisphere conditions. **c,** Decoder performance as a function of the relationship between angular error and trial acquisition time during unimanual blocks. No significant differences between groups in terms of angular error or acquisition time were observed. The center of cross hairs represents the mean and the length of the black bars represents the standard deviation. Diamonds with solid colors on the left side represent the left hemisphere, diamonds with solid colors on the right side represent the right hemisphere, and completely filled diamonds represent both hemispheres. **d,** Decoder performance as a function of the relationship between angular error and trial acquisition time during bimanual blocks. During the DL condition, an increase in angular error resulted in a decrease in overall performance. Using NDR and both hemispheres shows no differences between angular error or acquisition time. The ipsilateral angular error in the DL condition was significantly higher than the contralateral cursor in the same condition and the contralateral cursor angular error in the NDR condition. Acquisition time during the DL condition was significantly higher than both NDR and both hemispheres.

For bimanual tasks, we hypothesized that using decoders built from neural activity in both hemispheres would result in the best performance in terms of success rate, followed by the DL hemisphere and lastly the NDR hemisphere. Contrary to this hypothesis, a decoder built from neural activity in both hemispheres, or from activity from the NDR hemisphere alone, resulted in the highest success rate across the bimanual conditions (Both hemispheres: 81.5% ± 9.3%, NDR hemisphere: 79.3% ± 4.7%; no significant difference, Tukey’s HSD, q_s_=-0.02, *p*=0.956). Notably, T18 was able to gain bimanual control from a single hemisphere, only when neural data from the NDR hemisphere was used. Further examination showed that when using the NDR hemisphere for the bimanual task, both angular error (left hand: q_s_=-8.61, *p*=0.804. Right hand: q_s_=4.13, *p*=0.989) and acquisition time (q_s_=1.11, *p*=0.757, Fig.3d, sTable 3) were not different from the angular error and acquisition time when using both hemispheres. To confirm this observation, we disconnected the cables from the headstages connected to arrays in the DL hemisphere to ensure only data from the NDR hemisphere could be recorded. We repeated the block and no difference in bimanual performance was observed.

Despite having the majority of the arrays (4 of 6) and correspondingly the most channels recording neural data (256 of 384), a decoder built from neural activity in the DL hemisphere resulted in the *least* accurate performance of the three bimanual conditions. The success rate using the DL hemisphere was significantly lower (42.1% ± 8.1%, Fig.3b) than using both hemispheres (q_s_=-0.39, *p*=0.005) and the NDR hemisphere (q_s_=-0.37, *p*=0.006). Further examination showed the means of both angular errors (one-way ANOVA, F=4.77, *p*=0.012) and acquisition times were significantly different (one-way ANOVA, F=7.64, *p*=0.022). Specifically, the left-hand cursor angular error (47.6° ± 9.4°) was significantly higher than the right-hand cursor angular error (18.7° ± 2.9°) in the bimanual task using the DL hemisphere (q_s_=28.93, *p*=0.01, Fig.3d), whereas no significant difference in angular error between cursors was observed in the NDR hemisphere (q_s_=-7.48, *p*=0.88) or both hemispheres (q_s_=1.13, *p*=0.86, Fig.3d). The difference in angular error was also visible during DL blocks, as T18 was able to move the contralateral (right) cursor to the target, whereas he often failed to move the ipsilateral (left) cursor to the target. The acquisition time in the DL condition was therefore significantly slower than NDR (q_s_=-0.37, *p*=0.006) and both hemispheres (q_s_=-0.39, *p*=0.005).

### Neural coding differences between left and right hemisphere

Because the NDR hemisphere afforded a higher success rate during bimanual cursor control compared to the DL hemisphere, next we examined the neural basis for the difference in performance per hemisphere. We hypothesized that to support online bimanual cursor control using only the NDR hemisphere, the encoding of left and right wrist movement is more independent in the NDR than the DL at the single unit or population level. We ran a separate instructed delay task (Fig.4a) in which T18 was instructed to move one or both hands in one of four directions: up, down, left, right or no movement. He attempted joystick movements holding an imaginary joystick with the same power grip for his left and for his right hand. In total, 25 combinations of left- and right-hand movements (e.g. left hand up & right hand right, Fig.4a) were cued 24 times per class, equally distributed over 6 blocks on a single session day (Fig.4a and methods for details). In the remaining sections, we assess the neural encoding differences through decoding analysis, latent space analysis and computational similarity.

**Fig. 4.**
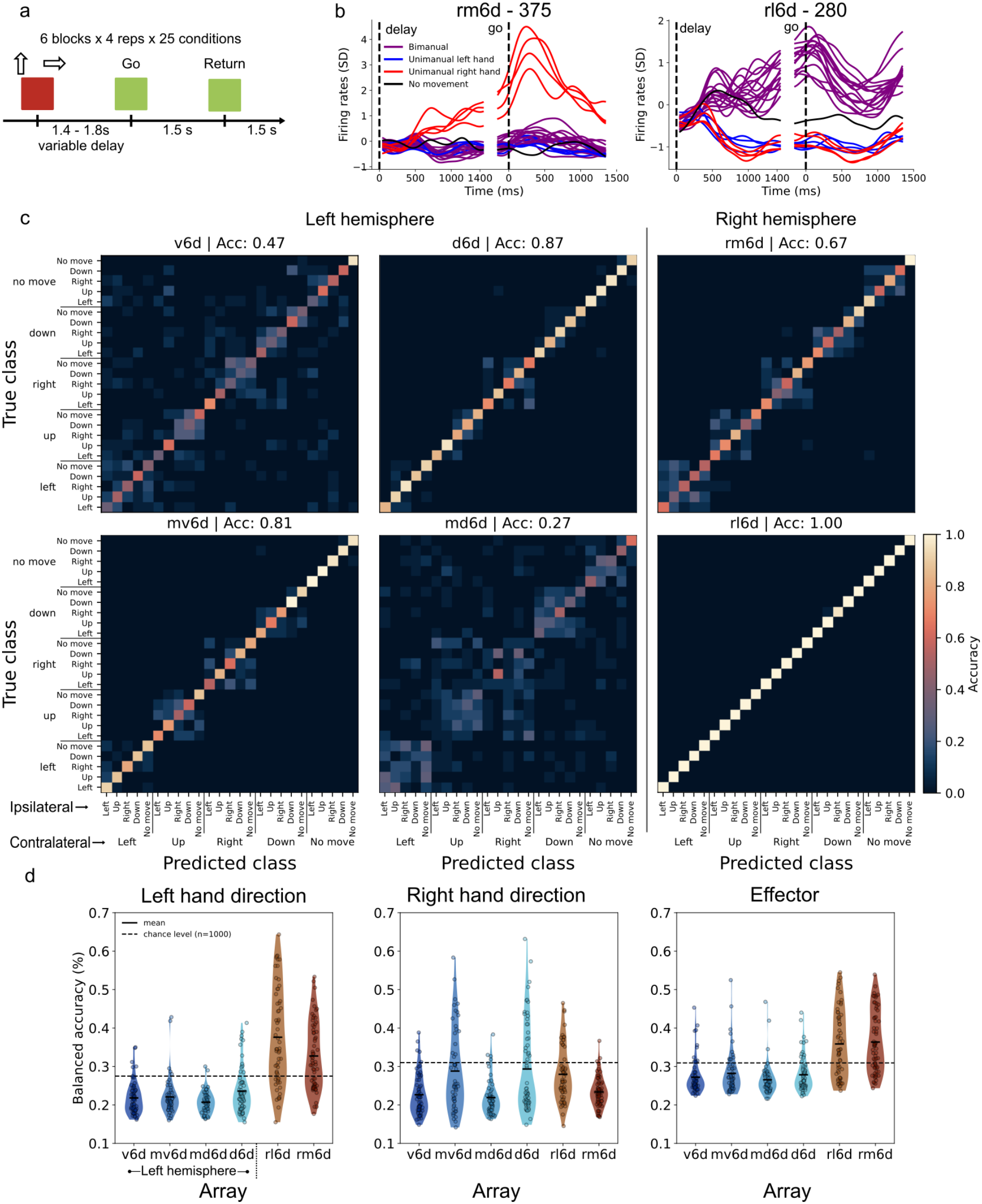
| Encoding properties across hemispheres. **a,** Neural encoding properties were assessed through an instructed delay task over 25 uni- and bimanual movements. The movements comprised all combinations of four directional wrist movements and one no-move class per hand. In the example shown, the participant is instructed to, at the same time, attempt the wrist movement with his left hand that would move the left cursor up, and attempt the wrist movement with his right hand that would move the right cursor to the right. **b,** Example mean firing rates per condition in two hand-picked unique electrodes, both located in the right hemisphere. The left example exclusively encodes unimanual ipsilateral movements. The right example encodes bimanual movements, where the firing rate increases during bimanual trials, and decreases during unimanual trials. Title describes array and electrode ID. Black: no movement, red: unimanual right-hand movement, blue: unimanual left-hand movement, purple: bimanual movements. Left vertical dashed line: start of delay period, right vertical dashed line: start of go period. **c,** 25-class decoding performance per array using 5-fold cross-validated LDA. Acc: decoder prediction accuracy. Labels are sorted by contralateral movement direction. **d,** Single electrode decoding performance using 5-fold cross-validated LDA. Left- and right-hand direction consisted of up, down, left, right and no movement for both uni- and bimanual trials. Effector engagement included no movement, unimanual-right-hand movement, unimanual-left-hand movement and bimanual movement, regardless of direction. Chance level (horizontal dashed lines) was set at the maximum 95th percentile over the distribution of permuted (n=1000) decoder accuracies across electrodes (see methods), where decoder accuracies exceeding this threshold are considered significant.

First, we examine the encoding properties across hemispheres by decoding the information content at the array and individual electrode level. We fitted a linear discriminant analysis classifier using five-fold cross-validation on the threshold crossings and evaluated the performance by classification accuracy. Threshold crossings in individual electrodes displayed heterogeneous firing patterns across movement conditions, with a variety of patterns differentiating ipsilateral, contralateral, and bimanual intended movements (Fig.4b). Array level offline classification resulted in perfect prediction of all 25 classes (accuracy = 1.00) using a classifier calibrated on all six arrays (sFig.1). Classifiers calibrated on each individual array predicted all movements with varying performance, ranging from 0.27 accuracy (array md6d) to perfect accuracy (1.00, array rl6d). The array-specific classifiers tended to successfully predict contralateral movement but mispredict ipsilateral movement (Fig.4c), presenting as a square pattern on the diagonal of the confusion matrices after sorting the class labels by contralateral hand movement (Fig.4c). This pattern is observed for arrays in both hemispheres, except array rl6d (Fig.4c, bottom right): this array predicted all 25 conditions perfectly (1.00 accuracy). However, the information in array rl6d is not the sole driver of all-array decoding performance; a decoder calibrated on all arrays *except* rl6d classified hand movements with near perfect accuracy as well (accuracy = 0.99, sFig.1).

Next, we examined the information content of threshold crossings recorded at individual electrodes by calibrating a classifier per electrode (LDA, 5-fold CV) to predict various groups of conditions. We predicted left-hand and right-hand direction as well as which effector was engaged (that is, no movement, unimanual-left, unimanual-right or bimanual movement, Fig.4d, top row). Left-hand direction was predicted significantly above chance (maximum 95th percentile of 1000 permutations per electrode) by threshold crossings in most electrodes in the right hemisphere (rl6d: 67%, rm6d: 63% significant electrodes), whereas only a few electrodes in the left hemisphere (v6d: 8%, mv6d: 8%, md6d: 3% and d6d: 19%, Fig.4d, top left). The right-hand direction was predicted above chance by 8%, 27%, 6% and 38% of electrodes per array in the left hemisphere (Fig.4d top middle, blue colors). In the right hemisphere, 23% and 3% of electrodes predicted right-hand direction above chance (Fig.4d top middle, red colors). Effector engagement could be predicted predominantly by threshold crossings in individual electrodes in the right hemisphere (rl6d: 58%, rm6d: 66% significant electrodes, Fig.4d, top right), whereas at most 18% of electrodes in the left hemisphere could predict effector engagement above chance (v6d: 17%, mv6d: 17%, md6d: 5% and d6d: 18%).

### Latent neural dynamics across hemispheres

Next, we evaluated the population level encoding of wrist-directional movement in the DL and NDR hemisphere. We applied demixed principal component analysis (dPCA)^36^ to the instructed delay task to visualize the latent neural dynamics. dPCA decomposes neural data into latent spaces that explain variance with relation to multiple task-related marginalizations. We marginalized the neural data into time, left-hand movement, right-hand movement and the left-right-hand interaction.

First, we applied dPCA to all neural data from the instructed delay task during the go-phase. Over the first 15 components, dPCA explains 85.4% of the total variance (Fig.5a). Left-hand movement accounts for 34.6% of the variance, time accounts for 24.9% (Fig.5b), right-hand movement for 23.3% (Fig.5c) and left-right interaction for 9.0% (Fig.5d). In the space spanned by the first two components for left- and right-hand marginalizations, the mean response per class is clustered by contralateral hand movement (Fig.5b,c). In the left-right interaction marginalization (Fig.5d), the movements were organized in a cross-like shape, where one axis encodes the interaction between the hands. Specifically, from parallel (0- or 180-degree difference in movement direction between hands) to perpendicular (90-degree difference between the hand movement directions). The other axis encodes the movement with no interaction: no-move and all unilateral movements.

**Fig. 5.**
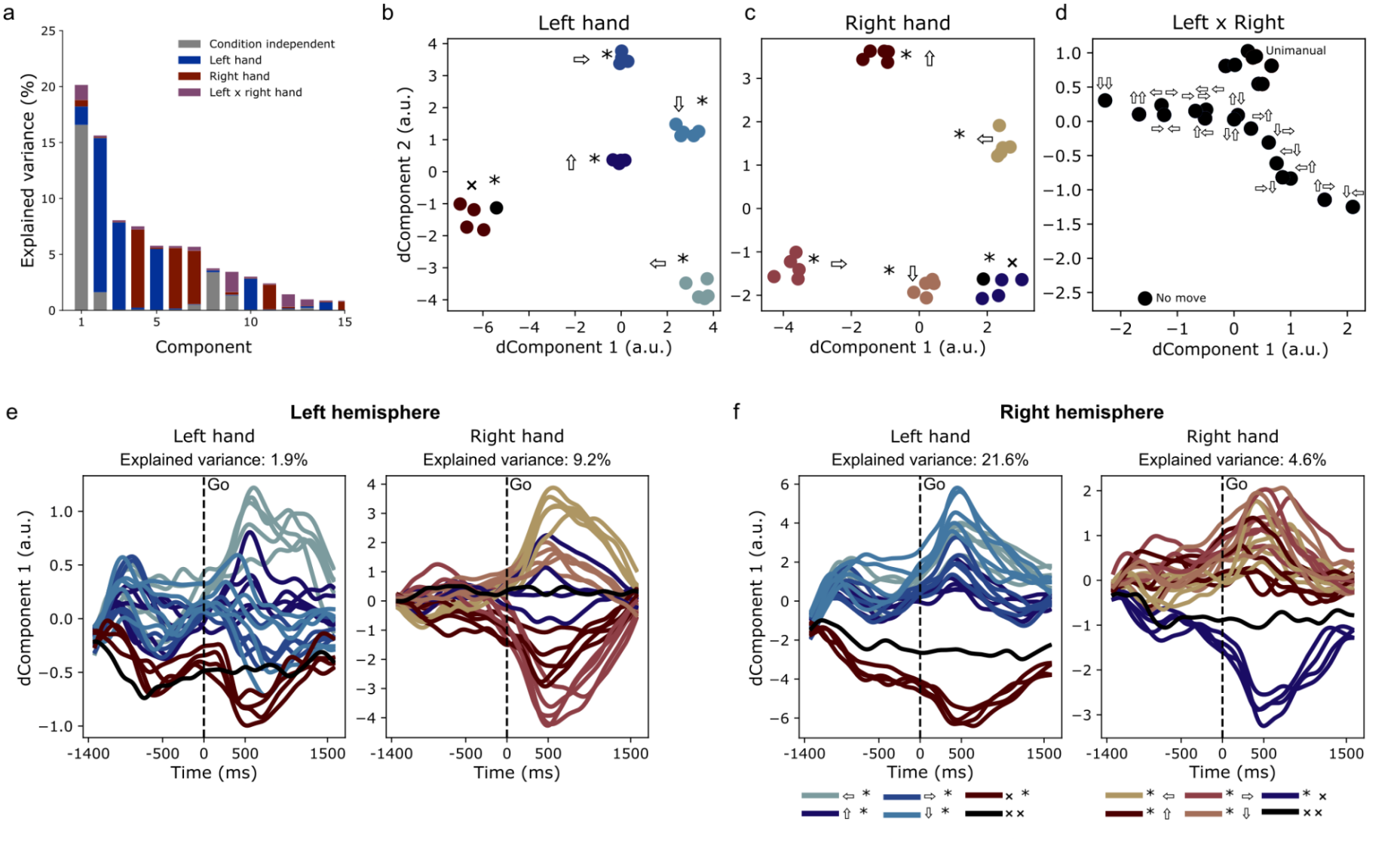
| Demixed principal component analysis. dPCA reveals separation at the start of the cue phase in the NDR hemisphere, but not in the DL hemisphere. Each condition (one circle or line) is colored by the movement of the marginalized hand. i.e. for any left-hand marginalization, the conditions are colored by the left-hand movement direction (blue hues). **a,** The first 15 demixed principal components (dPCs) explain 85.4% of variance of neural activity using threshold crossings pooled across electrodes in all arrays during the go-phase of the instructed delay task. All components explain 91.8% of variance. **b,** Mean condition activity in the first two dPCs in the left-hand marginalization during go-phase. Each dot represents the mean response per condition. Each cluster label pair represents the left- and right-hand movement direction. (⇨): specific movement direction. *: any movement direction, ✕: no movement. **c**, Same as (**b**), for the right-hand marginalization. **d,** Mean condition activity for the left- and right-hand interaction marginalization. Bimanual conditions are organized by perpendicular (e.g. up and left) and parallel (e.g. up and down) hand movements. **e,** Response in dPC1 during cue and go-phase left- and right-hand marginalization after applying dPCA to the left hemisphere neural data. **f,** Same as (**e**) after applying dPCA to the right hemisphere. Note different y-axes, selected to reveal the time-evolving variance in each hemisphere and hand.

Then, we reapplied dPCA on the neural data recorded in the DL and NDR hemisphere separately to compare how population level activity encodes left- and right-hand movements. In the DL hemispheric latent space, the right (contralateral) hand accounts for 30.3% of the variance, and the left (ipsilateral) hand accounts for 4.9%. In the first component (Fig.5e), the first demixed component of the left-hand marginalization explains 1.9% of the variance and weakly separates the ipsilateral directions after the go-cue (t=0). The right-hand marginalization (9.2% explained variance) separates the contralateral hand direction after go-phase. In the NDR hemispheric latent space, the left (contralateral) hand accounts for 56.5% of the variance, and the right (ipsilateral) hand for 11.1%. In the first component (Fig.5f), both the left (contralateral, 21.6% explained variance) and right (ipsilateral, 4.6% explained variance) hand marginalizations separate all conditions that involve the arm of the marginalization after cue presentation (t=-1400 ms) instead of after the go-cue (t=0) until the end of the go-phase (t=+1500 ms). For example, in the left-hand marginalization (Fig.5f, left panel), all conditions that involve left-hand movements (blue colors) are separated from no-move (black) and right-hand movements (red). For the latent neural dynamics per array, see sFig.2. The separation of effector does exist in the DL hemisphere, although only present in the 2nd and 3rd component: the 3D latent neural response in both hand marginalizations and hemispheres presents as a flower-like pattern, to varying degrees in strength (sFig.4).

### Computational characteristics per hemisphere

Finally, we asked whether neural activity in individual channels that share similar encoding of bimanual wrist movements is spatially local or distributed across hemispheres. A local organization may support specific specializations per hemisphere. For example, a motor-dominant hemisphere specialization in contralateral hand movement and motor non-dominant hemisphere in bimanual movements. Alternatively, a distributed organization may support bimanual movement through spatially distributed subnetworks that span both hemispheres. To assess this, we employed a spatially agnostic analysis called SIMNETS, that examines the computational similarity between activity recorded at individual channels across the hemispheres.

SIMNETS revealed three main clusters of channels (Fig.6a). The first cluster (n=79) includes channels almost exclusively in the right hemisphere (Fig.6a,b, blue), the second cluster (n=92) is mixed across hemispheres (Fig.6a,b, green), and the third cluster (n=190) includes predominantly channels in the left hemisphere (Fig.6a,b, yellow). To evaluate potential encoding differences across the three possible subnetworks, we reran the single and population level analysis on each identified cluster in the CS matrix. Each cluster accurately predicted all 25 classes (accuracy > 0.96, sFig.3). We then split the individual electrode predictions per cluster for the left- and right-hand direction and effector engagement. 81.0% of single channels in cluster 1 predicted left-hand direction, whereas 26.1% and 10.0% of cluster 2 and 3 predicted left-hand direction. Most channels in cluster 2 predicted right-hand direction (29.3% vs 11.4% and 16.8%), although cluster 3 contained the highest absolute count of channels. Single channels that predict effector engagement are predominantly in cluster 1 by percentage (74.7% vs 32.6% and 14.2%). Note that the subnetwork that displayed the highest number of channels encoding effector engagement was the one dominated by the NDR hemisphere (59.4% of all channels in the NDR hemisphere).

**Fig. 6.**
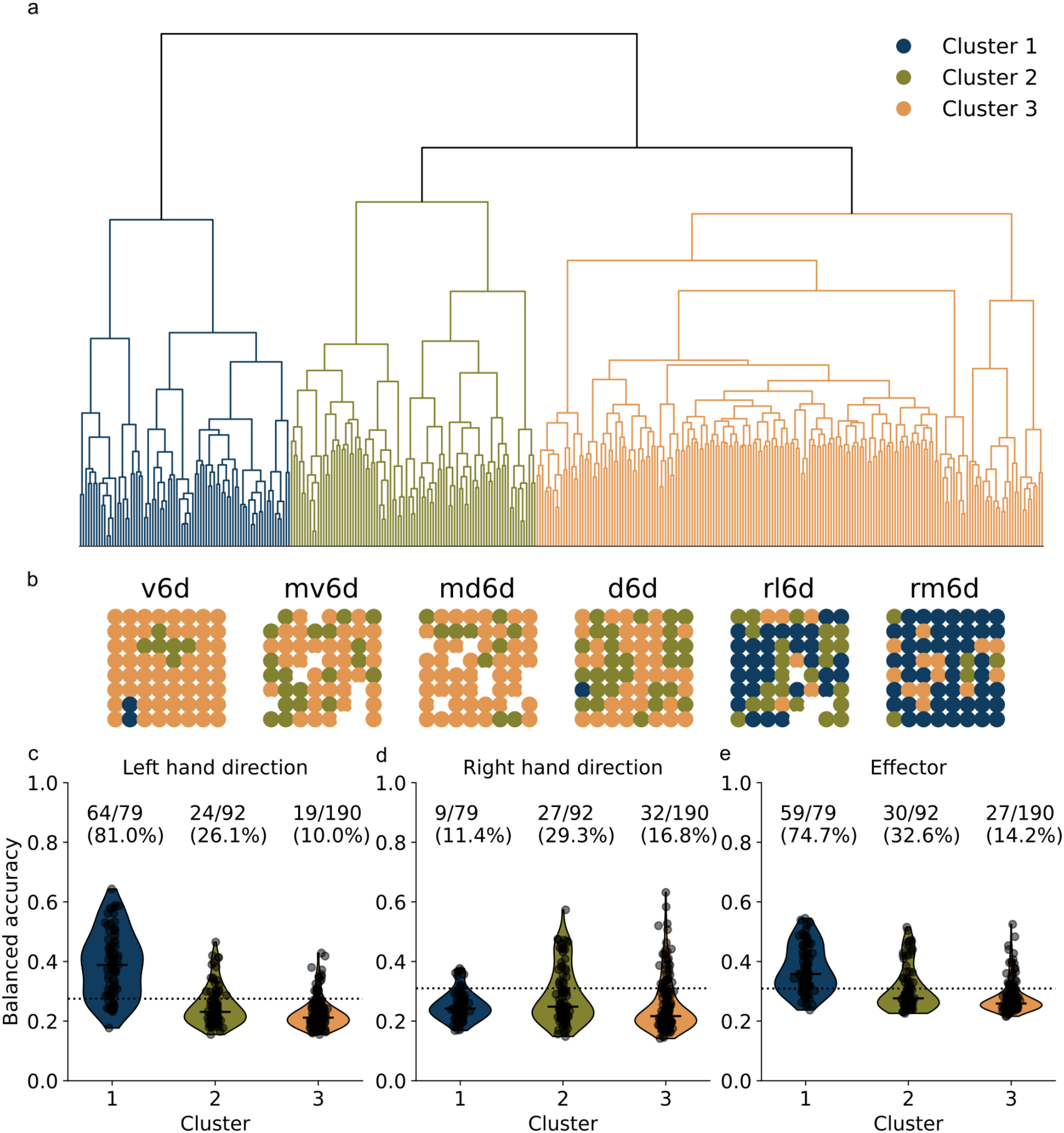
| SIMNETS reveals a bimanual computational subnetwork in the NDR hemisphere. **a,** Dendrogram generated using Ward’s method on the SIMNETS Computational Similarity matrix. Each leaf corresponds to a single electrode. **b,** Spatial distribution of clustered channels on arrays. Excluded channels did not yield threshold crossings. **c-e,** Single electrode prediction (same as Fig.4d) of the left-hand direction, right-hand direction and effector engagement, split per cluster. Values represent absolute and relative number of channels that predict significantly above chance.

## Discussion

We demonstrated an iBCI that enabled a person with tetraplegia (BrainGate clinical study participant T18) to control two cursors simultaneously on the first day of iBCI use. Additionally, we show that T18 can independently control both cursors solely using the non-dominant right (NDR) hemisphere with a success rate that exceeds the success rate obtained using the dominant left (DL) hemisphere. Single and population level decoding, latent-space and computational analysis demonstrate that T18’s NDR hemisphere contains ensemble activity that is different from the DL hemisphere.

Specifically, 58% and 66% of electrodes per array in T18’s NDR hemisphere contain information about which hand is engaged on a single electrode level, while at most 18% of electrodes per array in the DL hemisphere do so. Both hemispheres contain arrays with most single electrodes predicting movement direction of the contralateral hand, while the distribution of single electrodes that predict effector engagement is strongly skewed towards the NDR hemisphere. SIMNETS analysis corroborates the difference between the DL and NDR hemisphere and reveals a subnetwork rich in effector-related information located almost entirely in the NDR hemisphere. The population level dynamics in latent space suggest that the NDR hemisphere contains additional information on which effector is engaged, as the first component of the left- and right-hand marginalization in the NDR hemisphere (Fig.5f, -1400 ms to 0 ms) separates the involvement of the contralateral hand from the start of the cue phase, whereas this does not happen in the DL hemisphere (Fig.5e, note the difference in y-axis). Instead, the DL hemisphere separates the contralateral hand movement direction from the go-cue (Fig.5e, 0 ms to 1500 ms). However, effector specific information does exist in the DL hemisphere, albeit only in the 2nd and 3rd components, to varying degrees in strength (sFig.4).

These data suggest asymmetric encoding properties across the hemispheres, where the DL hemisphere is more tuned towards contralateral movement and the NDR hemisphere is more tuned towards effector engagement. This asymmetric encoding may explain why, during online bimanual control, T18 failed significantly more trials using his DL hemisphere than his NDR hemisphere (57.9% vs. 20.7% failed trials, respectively), a difference driven by a significantly higher angular error for the ipsilateral (left) cursor than the contralateral (right) cursor during the DL blocks. During these blocks, T18 was able to move the right cursor to the target, but failed to move the left (ipsilateral) cursor to its target independently of the right cursor. The difference in cursor control using the DL hemisphere is consistent with previous bimanual iBCI literature. Deo et al. (2024) report a similar effect in terms of correlated cursor movements using a linear decoder, and solved it by using a deep learning approach.^22^ Downey et al. (2020) report a similar observation for one participant during a simultaneous two-dimensional reaching task using two robotic arms, who achieved a success rate of 52.1% for the left arm and 95.8% for the right arm.^8^ All participants are reported as right-hand dominant and have MEAs placed in their left precentral gyrus. Hemispheric asymmetries in humans are also observed through transcranial magnetic stimulation,^37^ where intracortical inhibition during bimanual tasks was only seen in the dominant hemisphere, and stroke, where differences in online motor correction was observed between participants with left or right hemispheric damage.^38^ Finally, asymmetries may also be explained by the dynamic dominance theory of handedness, which postulates that the left and right hemisphere in right-handed people are specialized in predictive and online control.^32,39^

Despite this, it is unlikely that the reported observations are solely due to statistical differences. Under the null hypothesis that each array contains an equal number of electrodes that predict the effector significantly above chance during the instructed delay task, the probability of observing the distribution of electrodes observed here (Fig.4) is *p*=5.3 × 10^-19^ (χ²(5) = 95.3). However, several alternative hypotheses exist that could explain the observed asymmetric encoding properties. First, the reported observation could be specific to participant T18, and may reflect SCI-related cortical reorganization, including potential shifts in cortical representations and altered sensorimotor connectivity.^40,41^ Second, although we label the functional location of the arrays through the parcellation by the MRI-based Human Connectome Project^42,43^, these labels cannot be considered ground truth. It is possible that the arrays in one precentral gyrus are actually in Brodmann area 4 instead of area 6, which could result in the observed encoding asymmetry. For example, a study in monkeys reports a subregion in M1 where relatively more neurons are tuned to left- or right-hand finger movements (albeit during unimanual movements).^44^ Third, while the surgical goal is to insert arrays fully, the exact location on the gyrus, thickness of the overlying arachnoid and the angle of array insertion, among others, could all affect the cortical layer(s) from which each array records. However, although one array resulted in superior decoding accuracy over all other arrays, both arrays in the right hemisphere exhibit a similar ratio of significant electrodes that predict the effector. Furthermore, the first cluster extracted by the spatially agnostic SIMNETS method contains electrodes almost exclusively located in both NDR arrays. To support the evaluation of lateralization or handedness, future studies should include handedness reports using validated measurement tools.^45,46^

Finally, dPCA revealed that the left-right interaction during bimanual movements is organized in a single cluster by parallel (e.g. up and down movements) and perpendicular (e.g. left and up) movements in the first two dPCs. We hypothesize that this effect may be related to the effort required to perform them. It may require more coordination and cognitive effort to move in perpendicular directions than parallel directions. On a muscular level, perpendicular movements require an additional antagonistic muscle pair (e.g. left wrist ulnar and radial deviation, right wrist flexion and extension), while parallel movements can be performed with the same antagonistic muscle pair with different activation patterns (e.g. wrist flexion and extension for both hands).

In conclusion, continuous bimanual control can be achieved within minutes when recording from both or only the right hemisphere in T18. The asymmetry observed in ensemble activity between T18’s hemispheres seems to greatly facilitate decoding, and potentially makes the non-dominant (here, right) hemisphere a desirable target to fully restore bimanual movement for people with tetraplegia. Future studies involving more participants with bilaterally placed microelectrode arrays, potentially with different neurological conditions are needed to verify the observations and how they generalize.

## Online methods

### Participant

We recorded data from one participant, designated as T18, enrolled in the ongoing BrainGate pilot clinical trial (www.ClinicalTrials.gov; Identifier: NCT00912041). T18 is a 48-year-old male with tetraplegia from a cervical spinal cord injury (C4 AIS-A). T18 is right-handed: 39 on the Waterloo Handedness Questionnaire - Revised^45,47^ and 100% on the Edinburgh handedness inventory^48^. T18 has six 64-channel Neuroport electrodes (Blackrock Neurotech) placed in the bilateral hand knob areas (Brodmann area 6d) of which four are in the left hemisphere and two in the right hemisphere. All research sessions were performed at the participant’s place of residence. T18 sat either upright or reclined in his wheelchair. A computer monitor was placed in front of T18 to display the experimental task.

### Neural signal acquisition and processing

Neural voltage time-series were recorded and digitized at 30 kHz and 16 bits per sample using the Neuroplex-E system (Blackrock Neurotech). Neural data were acquired in real time from six microelectrode arrays attached to three percutaneous connectors on T18’s head. The signals were transmitted through mini-HDMI cables to two Gemini hubs (Blackrock Neurotech), before being processed by a neural signal processor (Blackrock Neurotech). Voltages were digitally filtered using a 4th-order Butterworth band pass filter between 250 Hz and 5 kHz using the filtfilt implementation by the SciPy Python library. Linear regression re-reference (LRR)^49^ was applied to reduce artifacts in the recorded neural data. LRR assumes that noise in one channel can be predicted by a weighted sum of the other channels, and unlike common average referencing, does not assume equal noise across channels. LRR models the recorded voltage in channel *c* by a linear combination of all channels except *c* plus the signal of interest:

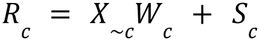

Where *R_c_* is the recorded voltage in channel *c, X*_∼*c*_ is the recorded voltages in all channels except *c*, *W_c_* is the modeled weight matrix and *S_c_* is the signal of interest. *W_c_* is estimated by least squares regression. Two features per electrode, non-causal threshold crossings and spike band power, were extracted from the re-referenced neural signal. Non-causal threshold crossings were retrieved by spike events where the recorded voltage crossed a threshold of -3.5 times the standard deviation. Both LRR weights and spike thresholds were calculated based on filtered 30 kHz neural signals recorded from a 3-minute reference block that ran at the start of each session. Spike band power was calculated by squaring the filtered voltages. Finally, the data was binned into 20 ms bins for the continuous cursor task and 10 ms bins for the instructed delay task. Binned threshold crossings were calculated by counting the number of times the signal crossed the threshold per bin. Binned spike band power was calculated by taking the mean response per bin. During the online cursor control task, incoming data was z-scored using the mean and standard deviation over a 3-minute length rolling window. Normalization at the start of the block was initialized using the mean and standard deviation of the previous block, if available. All data was recorded and processed using the modular BRAND^50^ framework.

### Online bimanual cursor task

T18 was asked to perform a series of cursor control tasks including a unimanual eight-way center-out-and-back task, unimanual grid task, and bimanual move-hold, move-both and a move-mixed grid task.

To introduce T18 to the task step-wise, the first session (trial day 23) started with a unimanual task controlled by attempted movement of his dominant right hand, followed by a unimanual task using attempted movement of his non-dominant left hand. Then, we proceeded with the bimanual tasks (see sTable.1 for the full session). The unimanual center-out tasks were performed using attempted movements of both the left and right hand, where either blue (left hand) or red (right hand) targets appeared in 8 evenly distributed directions. The instruction was to move the cursor to the target, continuously dwell on the target for 300 ms and return to the center. Unimanual tasks were only used on the first session day to introduce T18 to iBCI cursor control and to decide on a control strategy. Center-out tasks were also used during the per hemisphere iBCI performance analysis (Fig.3a). All unimanual center-out tasks were trained using rapid calibration and no unimanual data was used for bimanual calibration.

The remaining tasks were all bimanual tasks with the same goal of moving both cursors to their corresponding targets. During the bimanual tasks, the left hand was used to control the left cursor and the right hand was used to control the right cursor. The corresponding cursors and targets were matching in label, color and shape. The left cursor and target were colored blue and the right cursor and target were colored red. The goal of the grid task is to move the cursor to the corresponding targets and simultaneously dwell on both targets for at least 300 ms. Once successful, a new set of targets appeared immediately. T18 actively controlled both cursors at all times, requiring him to hold one cursor on target while moving the other cursor to its corresponding target. For the center-out tasks, the targets appeared radially around a center target and required T18 to move the cursor to the target and then return to the center; only one target was visible per trial. In the bimanual task, both targets appeared on an invisible 7 by 7 grid. Except for the first session, the distance between the target and the edge of the playing field was larger than the diameter of the cursor, allowing for cursor excursion to exceed a target.

The move-hold, move-both and move-mixed categories refer to how targets in a new trial are presented. During move-hold blocks, only the left or right target moved to a new location (in random order). During move-both blocks, both targets moved to a new location. Move-mixed blocks were a combination of move-hold and move-both trials, where either one or both targets moved to a new location every new trial, in random order. The different options were initially included to assess whether the way targets were presented influences decoder fit. Eventually, after observing no notable difference between the move-hold and move-both tasks, we merged them into a single move-mixed task for efficiency.

### Control strategy

One of our goals was to evaluate whether T18 was able to gain neural control of two cursors simultaneously on the first day of iBCI-use. T18 was iBCI-naive and had no preferred control strategy at the start of the first day. To aid T18, we suggested several ways to control the cursor, but let T18 decide on the most intuitive option for him. After some exploration through trial and error, T18 decided on a different strategy per hand during online cursor control. To control the right cursor with his right hand, he imagined holding an Atari 2600 gaming joystick with a side power grip. To move the right cursor up, he attempted to push the joystick forwards (ulnar deviation), while pulling it backward corresponded with the right cursor going down (radial deviation). Attempting to move the imaginary joystick left (pronation) and right (supination) moved the cursor left and right, respectively. To control the left cursor with his left hand, he imagined holding the imaginary joystick with a top five-finger pinch grip (holding the joystick between the tip of the thumb and all fingers with the hand hovering above the joystick). Up and down movements for the left cursor were controlled by wrist extension and flexion respectively. Moving the left-hand cursor to the left was controlled by pronation and moving the left-hand cursor to the right was controlled by supination. During the move-hold conditions in the first session (trial day 23), T18 was instructed to move one cursor at a time. During the move-both condition, T18 was instructed to move both cursors to their targets simultaneously. On trial day 197, the same move-hold and move-both conditions were included, but no explicit instructions whether to move the cursors sequentially or simultaneously were given. On trial day 198 and 548, we only cued move-mixed blocks and gave no explicit instructions either. After the last session, T18 verbally reported back that his current strategy is to move both cursors at the same time (sData.1). In the instructed delay task, T18 used the same side power grip for his left and right hand (see instructed delay task for details).

### Online cursor decoding

For online cursor control tasks, a single four-dimensional Kalman filter was used to predict velocities in the x and y direction for both cursors. Both threshold crossings and spike band power features were used. For most blocks, we used a rapid calibration paradigm^35^. Rapid calibration deploys a decoder node and calibration node in parallel that calibrates and deploys a model based on the incoming neural data. At the start of a rapid calibration block, T18 is instructed to attempt to move the cursors immediately, while no initial model is available to decode the neural signal. After three seconds, the calibration node calibrates a new model on the collected data up to that point, and broadcasts it to the decoder node. The decoder node then deploys the model and starts decoding velocities for each cursor, enabling the cursors to move. At the start of the block, the cursor performance is expected to be inaccurate, given the small amount of data available to the model up to that point. However, as the body of data increases over time, the model accuracy improves. During trial days 197, 198 and 548, the session started with a rapid calibration block. In the second block, the final model calibrated during the first block is applied, and no further models are calibrated during this block. Then, once each subsequent block finishes, a new model is calibrated using the optimal combination over all possible combinations of up to five previous blocks within one session (exhaustive grid search). That model is then deployed in the following block.

During each iteration, the calibration node performs the following steps. First, up to five minutes of neural data and task data is retrieved from the BRAND backend.^50^ The task data contains the vector from each cursor to the corresponding goal, called the goal vector, and is used as the modeling target. Features without activity (zero threshold crossings) were removed. The 120 features with the highest signal-to-noise ratio (SNR) were selected and a Kalman filter was calibrated. The selected features were not necessarily the same across iterations. High SNR indicates stronger task-related modulation relative to noise and was calculated according to Malik et al. (2011).^51^ Specifically, the steady-state variability of the latent state (i.e., cursor velocity) was computed under the fitted dynamics. SNR for each channel was then defined as the ratio of variance in neural activity explained by the latent behavioral state to variance attributable to noise. The decoder node, running in parallel with the calibration node, retrieved the most recent neural sample, rejected channels with biologically implausible values within that sample and predicted cursor velocities. Then, the predicted cursor velocities were rescaled to decrease lower velocities and increase higher velocities, after which a flat gain was applied. Between trial day 23 and day 197, we improved our decoder by including an extra post prediction step between prediction and rescaling. The extra step adjusts the cursor magnitudes in order to stabilize the cursor and reduce drift due to decoder offsets. First, we calculate the distribution of magnitudes during calibration from the previous ten seconds. Then the magnitude of the predicted velocities is normalized by the mean and variance of the magnitude distributions. Finally, the magnitudes are recentered at 0.5 and exponentially smoothed.

### Online cursor control metrics

Simultaneous cursor control during the bimanual block was evaluated by success rate, angular error and acquisition time. Success rate measured the overall ability to complete the task and was defined as the number of successfully completed trials divided by the total number of trials within a block. Movement accuracy was quantified through angular error, defined by error between the direction straight to the center of the target and the actual movement of the cursor at each time point. The median angular error is calculated over the period 200 ms after trial start until the first successful contact of the corresponding target by either cursor. The period after first touch of a target was excluded as the angular error becomes invalid when the cursor is on or close to a target: small movements close to the target can result in large angular errors, while the decoder quality has not changed. For example, if the cursor slowly drifts off the target during the hold phase, the angular error can read between 90 and 180 degrees. Finally, we calculated the acquisition time, which is the total time from start to the end of a trial. For all online cursor control blocks, the first 3 trials (at most 1 minute) were excluded before calculating cursor performance metrics, due to the artificially low performance at the start of rapid calibration blocks.

### Instructed delay task

To evaluate the neural responses during unimanual and bimanual movement, T18 performed an instructed delay task, evaluating all combinations of four directions and a no move condition for each hand. T18 imagined holding a joystick with a power grip for both hands. Although this differed from his preferred control strategy, he was asked to perform the task in this way so we could evaluate similar intended movements for each hand independently and in combination. In total, we recorded six blocks on a single session day, each block containing four repetitions of all 25 conditions. Each trial started with a preparation phase of a variable duration between 1.4 and 1.8 seconds, followed by a go phase of 1.5 seconds. The intertrial time was 1.5 seconds. During the preparation phase, a red rectangle was shown at the center of a computer screen. The required movement was instructed by two arrows shown above the center rectangle corresponding with the left- and right-hand instruction. Each arrow pointed in one of four directions, or showed a cross for no movement. During the go phase, the arrows remained visible and the red rectangle turned green, instructing T18 to attempt the movement. Finally, at the start of the rest (intertrial) phase the instruction ‘return’ was shown above the green rectangle, to instruct T18 to ‘return’ to the imagined starting position.

### Offline discrete direction decoding analysis

For 25-way offline classification, using threshold crossings and spike band power, a window between 200 ms and 1200 ms after the go-cue was extracted for each trial. Channels without spikes were excluded. The data was then split using five-fold cross-validation. On the training fold, the training data was z-scored per block and then over the full training fold. The mean response per trial was calculated and the top 100 features with the highest ANOVA F-score were selected. To decode, the mean and standard deviation calculated on the training fold were used to z-score the test data and a multi-class linear discriminant analysis (LDA) classifier using the least squares solver and Ledoit-Wolf regularization^52^ was used. Model performance was evaluated using classification accuracy.

For the single electrode decoding, three groups of movement categories were analyzed. The first two groups contain the left- and right-hand directions (up, down, left, right and no-move), respectively, and included unimanual, bimanual and no-movement trials. The third group contained four classes split by effector engagement: no movement, unimanual left-hand movements, unimanual right-hand movements and bimanual movements. For each electrode, the threshold crossings were used to calibrate a model using the same methods as the 25-way classification described above, except that feature selection was not applicable. Additionally, all samples within a trial were used for decoding. Performance was evaluated by balanced accuracy. A balanced metric was required due to label imbalance between the no-move and movement classes in each group, and because there are twice as many bimanual trials as unimanual trials. To calculate the chance level, we permuted the class labels and calibrated and evaluated a decoder using the same methodology as above. For each electrode, we permuted the labels 1000 times and calculated the 95th percentile accuracy from the resulting distribution. Chance level was then set at the maximum of the 95th percentiles observed across electrodes.

### Demixed principal component analysis

To evaluate neural ensemble activity in latent space, we applied demixed principal component analysis (dPCA) on the instructed delay task using only threshold crossings.^36^ dPCA decomposes neural data into marginalizations that explain variance related only to specific known variables in the experiment. For example, dPCA extracts the variance related to time that exists for any behavior. For an in-depth description of the methods, see Kobak et al. (2016).^36^ We used a custom Python implementation that produces the same metrics as the original MATLAB implementation. We used default parameters and cross-validated regularization. We marginalized the discrete classes in time, left-hand direction (no movement, up, down, left, right) and right-hand direction (no movement, up, down, left, right). Each marginalization was combined with that marginalization’s interaction with time (e.g. marginalization ‘left-hand direction’ was a combination of ‘left-hand direction’ and ‘left-hand direction ✕ time’ interaction.) This is because all neuronal components are expected to vary over time, so demixing these stimulus marginalizations from time is irrelevant. Given the task structure, we were not able to marginalize for effector and movement direction. All trials are aligned by the go-cue. Because the instructed delay task included a variable cue phase, the average latent responses during the cue phase are slightly misaligned. The explained variance over all components and marginalizations may not add up to 100%, as dPCA attempts to explain variance only for defined task variables.

### SIMNETS

The Similarity Networks framework (SIMNETS)^53^ was used to identify computational subnetworks between all electrodes across the two hemispheres. SIMNETS identifies computationally similar activity based on similarity in the firing patterns of individually compared channels across a set of trials using pair-wise spike train similarity (SSIM) matrices. By using SSIM matrices, SIMNETS captures the informational content embedded in the intrinsic structure of the neural activity patterns. Correlations between SSIM matrices are then used to embed putative channels in a computational similarity (CS) matrix, where channels with similar informational content (i.e. channels where the same sets of trials produce similar spiking outputs) will tend to cluster together, highlighting possible computational subnetworks, which can be described using established cluster statistics methods. The details of SIMNETS can be found in its original publication^53^, but here we briefly summarize SIMNETS as applied in this study. First, spike trains were extracted from the instructed delay task. Then, we extracted the go-period and replaced the binary threshold crossings with the corresponding timestamps, resulting in an array of timestamps per unit per trial in 1 ms resolution. Channels without spikes were excluded. This data was used as input to the SIMNETS framework. SIMNETS starts by calculating the intrinsic pairwise similarities between the spike trains per unit using the Victor-Purpura distance (q=10), resulting in a spike train similarity (SSIM) matrix per unit. Then, the computational similarity (CS) matrix is constructed by calculating the pairwise correlation between the SSIM matrices using the Pearson correlation. To extract computational clusters, we applied Ward’s method^54^ to the CS matrix.

## Data Availability

Data will be made available upon publication.

## Code availability

Code to replicate the main findings of this study is available in a public GitHub repository at https://github.com/mottenhoff/manuscript-bimanual-cursor-bci. Analysis was implemented using Python version 3.12.7 and NumPy version 1.26.4.^55^ Machine learning was implemented by scikit-learn version 1.7.1.^56^ Visualization was implemented by Matplotlib version 3.10.6.^57^

## Acknowledgements

The authors would like to acknowledge T18 and their carepartners, as well as Beth Travers, Maryam Masood, and Dave Rosler. This work is supported by Office of Research and Development, Department of Veterans Affairs (N2864C, A4820R, A2295R), NIH NIDCD (U01DC017844), NIH NINDS (U01NS123101), Cullen Education and Research Fund (CERF) Medical Engineering Prize for ALS, and the Cote Family TGS Foundation Endowed Chair in Neurotechnology. The content is solely the responsibility of the authors and does not necessarily represent the official views of the National Institutes of Health, or the Department of Veterans Affairs, or the United States Government. CAUTION: Investigational Device. Limited by Federal Law to Investigational Use.

