## Supplementary data for "Encoding differences between left and right precentral gyrus in an individual with tetraplegia revealed by simultaneous neural control of two cursors"

**sTable.1 |** Blocks run on the first session (trial day 23). Missing block numbers were invalid or excluded for use in this work. All blocks used rapid calibration.

| | | | |
|---|---|---|---|
| 1 | Unimanual | 8-way center-out | right |
| 2 | Unimanual | 8-way center-out | right |
| 3 | Unimanual | 8-way center-out | right |
| 4 | Unimanual | 8-way center-out | left |
| 5 | Unimanual | 8-way center-out | left |
| 7 | Bimanual | grid - move-hold | both |
| 8 | Bimanual | grid - move-hold | both |
| 11 | Bimanual | grid - move-both | both |
| 12 | Bimanual | grid - move-both | both |
| 13 | Bimanual | grid - move-both | both |

**sTable 2**: Hemisphere differences for unimanual control for each cursor (Fig.3c). On a group level, a small but significant difference was observed in angular error (one-way ANOVA, $F=3.38$, $p=0.039$). Post hoc Tukey’s HSD did not reveal significant differences between individual pairs ($p > 0.05$). All values are shown in mean ± std. DL: dominant left, NDR: non-dominant right.

| | Left cursor | | Right cursor | |
| --- | --- | --- | --- | --- |
| | Angular error left cursor (°) | Acquisition time (s) | Angular error right cursor (°) | Acquisition time (s) |
| DL hemisphere | 20.2 ± 0.8 | 7.4 ± 0.1 | 14.4 ± 2.1 | 4.9 ± 1.0 |
| NDR hemisphere | 16.2 ± 0.7 | 5.7 ± 1.7 | 18.3 ± 2.4 | 6.3 ± 1.0 |
| Both hemispheres | 14.7 ± 3.1 | 7.4 ± 1.0 | 13.7 ± 1.2 | 5.9 ± 1.0 |

**sTable 3**: Cursor control for bimanual control per hemisphere (Fig.3d). Note that acquisition time is the same for both left and right cursor because these are recorded simultaneously in bimanual blocks. The left cursor angular error using the DL hemisphere was significantly higher than the left cursor using NDR hemisphere (Tukey’s HSD, $q_s=28.75$, $p=0.012$) and right cursor using DL hemisphere ($q_s=28.93$, $p=0.011$). Acquisition time during DL blocks was higher than NDR ($q_s=-0.37$, $p=0.006$) and both hemispheres ($q_s=-0.39$, $p=0.005$). All other comparisons were not significant. DL: dominant left. NDR: non-dominant right.

| | Angular error left cursor (°) | Angular error right cursor (°) | Acquisition time (s) |
| --- | --- | --- | --- |
| DL hemisphere | 47.6 ± 9.4 | 18.7 ± 2.9 | 17.0 ± 0.4 |
| NDR hemisphere | 18.9 ± 1.1 | 30.5 ± 3.0 | 12.5 ± 1.6 |
| Both hemispheres | 27.5 ± 12.0 | 26.4 ± 5.5 | 11.4 ± 2.0 |

**sData.1 |** Verbatim instructions for bimanual cursor control and instructions reported back by T18. The first session contained two types of bimanual blocks: *Move-hold*, where at each new trial, only one target moved, and *Move-both*, where both targets moved to a new location in each new trial. After trial day 197, both types were combined into *move-mixed*, where either one or two targets moved to a new location in random order.

### Trial day 23 (session 1)

Move-hold block:

*… In this game, your goal is to move two cursors to their respective targets, matched by color. You will be cued to move one cursor to one target, while holding the other cursor still on the other target. Please try to only move one cursor at a time while holding the other one on the target. You may use the attempted movements from the previous blocks to control the cursors, so left-hand movements for the left cursor (blue) and right-hand movements for the right cursor (red). Please see this image to familiarize yourself with the game.*

Move-both block:

*In this block, you will have to move both cursors to their respective targets at the same time. The decoder will again be trained, so cursor movements can be unpredictable at the start. Please keep attempting to move the cursor in the right direction. We’d like to emphasize that this task is challenging and that we may not succeed for various reasons. …*

### Verbal report back on most recent bimanual cursor control strategy.

MCO: Can you repeat the instructions that you understood for controlling both cursors in the [task] T18: *Okay, using the joystick imagery, take the red cursor and move it to the [red target], which would be corresponding with my right hand, move that to the red target and the blue cursor, which corresponded by my left hand, and move that to the blue target.*

MCO: [regarding] the way you control the cursors and the joystick, do you use a specific strategy?

T18: *Yes, old school atari type controller, where your hand is wrapped around the joystick kind of like a pilot stick type thing and pushing forward to move up pulling backward to move down and then left to right and of course some diagonals as well.*

MCO: And is there any strategy in the order that you move the cursors?

T18: *No, just as soon as the target appeared, the goal was just get the cursor to the target as promptly and in the cleanest line possible.*

MCO: And do you move them sequentially or at the same time? Or do you switch [strategy]?

T18*: Simultaneously, but at times… If one ended up in the target before the second, I would just focus on maintaining that in the target and then pay more attention to the movement of the other one because it hadn't reached the target yet.*

MCO: Do you divide your attention or you completely switch attention?

T18: *No, just divide it.*

**sData.2 |** Improvements to our decoding software throughout the project.

Between trial day 23 and trial day 197 and between trial day 198 and trial day 548, we addressed several bugs and made changes to improve performance. For transparency, here the most notable are listed:

Between trial day 23 and trial day 197:

- The incorrect threshold file was selected after reference, resulting in altered spike counts due to use of the wrong thresholds that determine when a spike is detected in the signal.
- We included a post prediction exponential smoothing of the magnitudes, improving cursor stability.

Between trial day 198 and 548:

- To improve computing efficiency, we compile our nodes before running the nodes. One of our nodes did not compile before start-up due to invalid parameters, causing the node to compile during the start of the block. The node was therefore initially delayed and then caught up on the backlog of samples, causing a misalignment of neural data and task labels during the start of the block. This misalignment decreased decoder performance as this was included in the calibration data.
- We extracted normalization to a separate node, and included extra functionality that improved mean and standard deviation estimation.
- Throughout the nodes, we made changes that improved throughput and decreased latency, effectively reducing the time for data to go from recording to game output.

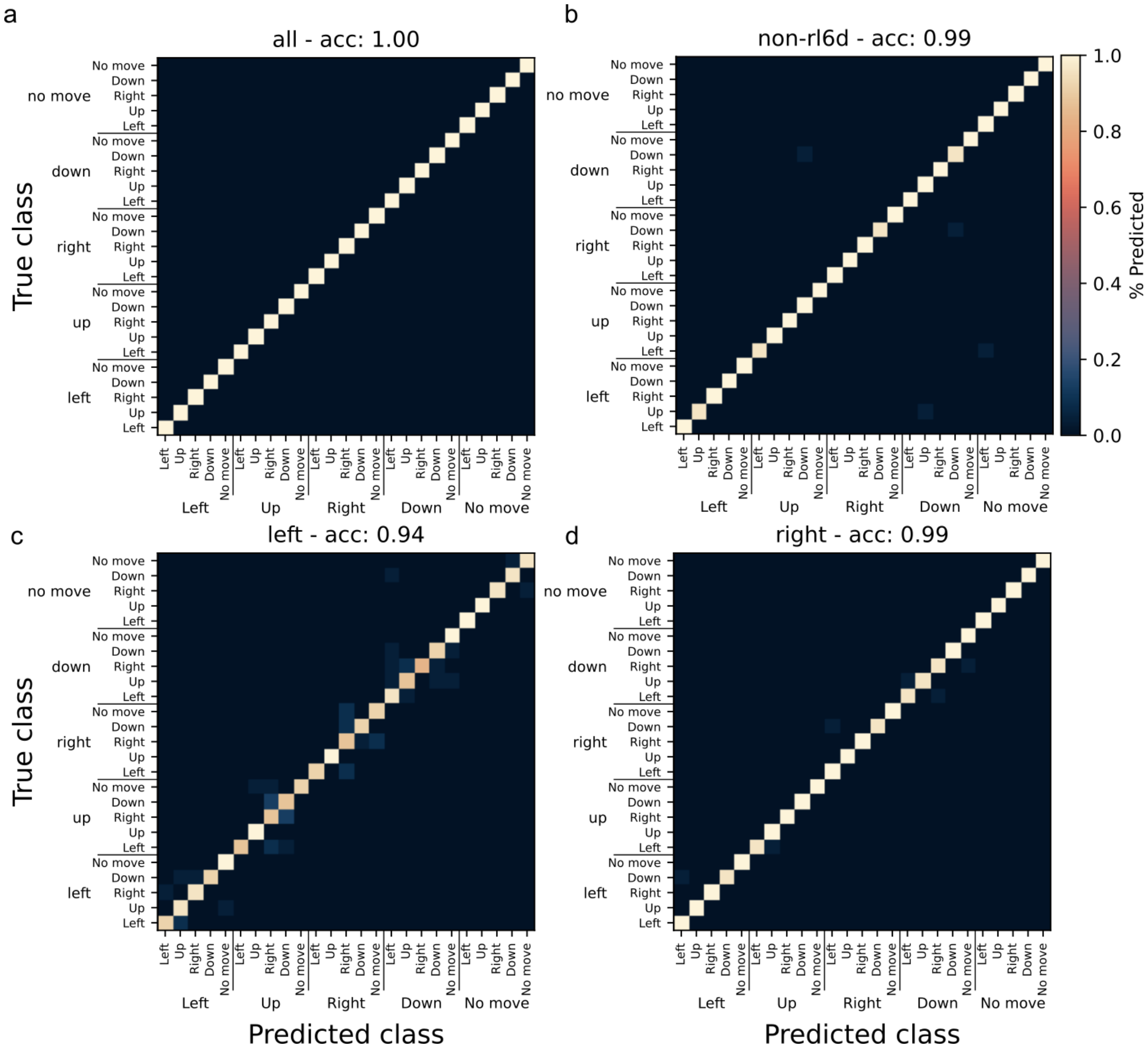


**sFig.1 |** Decoding performance for varying combinations of arrays. **a,** Decoding performance on all arrays. **b,** Decoding performance for all arrays except rld6d. **c,** Decoding performance using only arrays in the left hemisphere (v6d, mv6d, d6d, md6d). **d,** Decoding performance using only arrays from the right hemisphere (rl6d, rm6d).

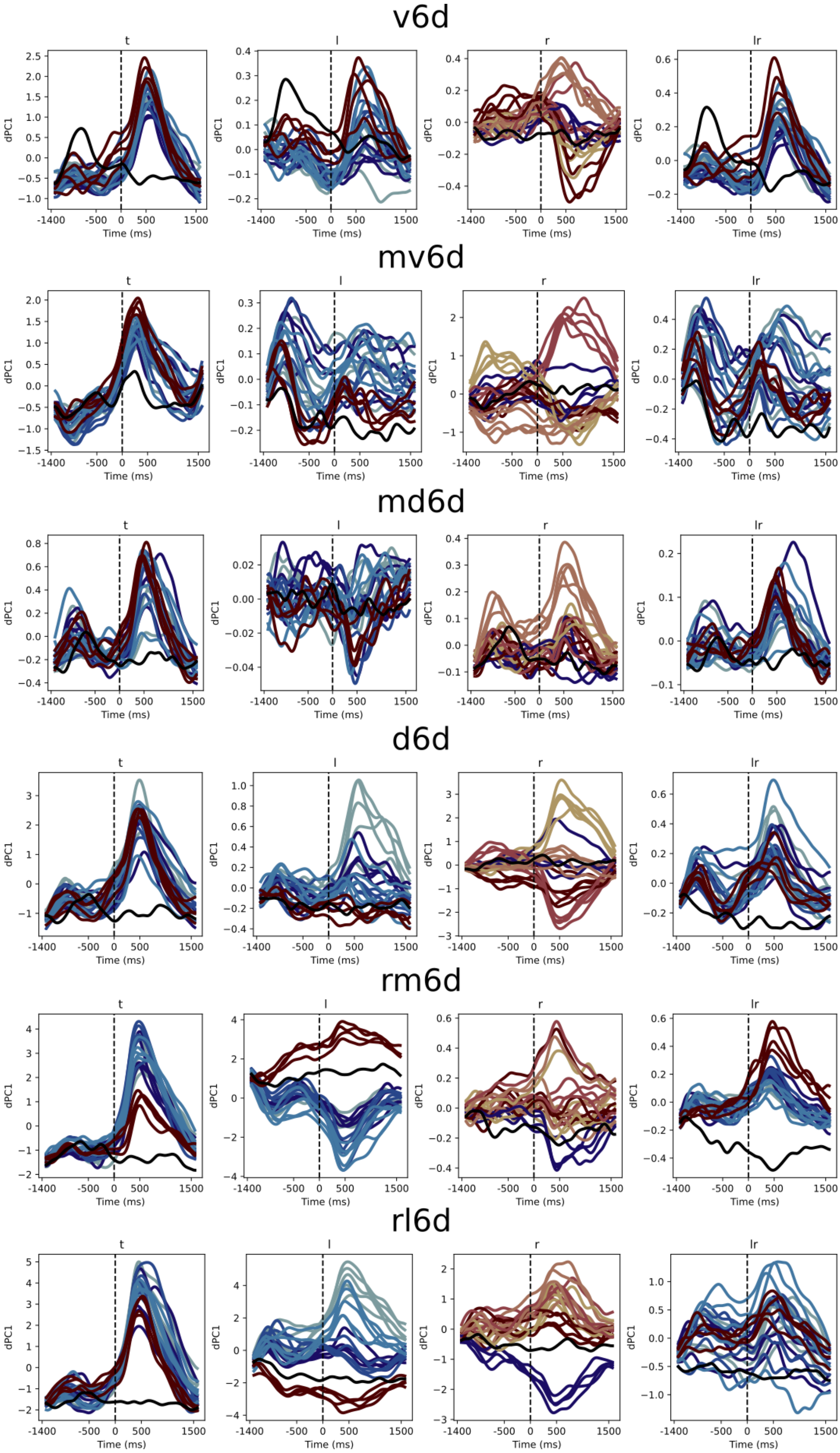


**sFig.2 | Time course of first dPCA component per marginalization for each array.** Marginalizations: t = time, l = left hand, r = right hand, lr = left- x right-hand interaction. Vertical dashed line is go-cue presentation. Variable delay phase is aligned to go-onset. Due to variable delay time, delay trajectories are slightly misaligned.

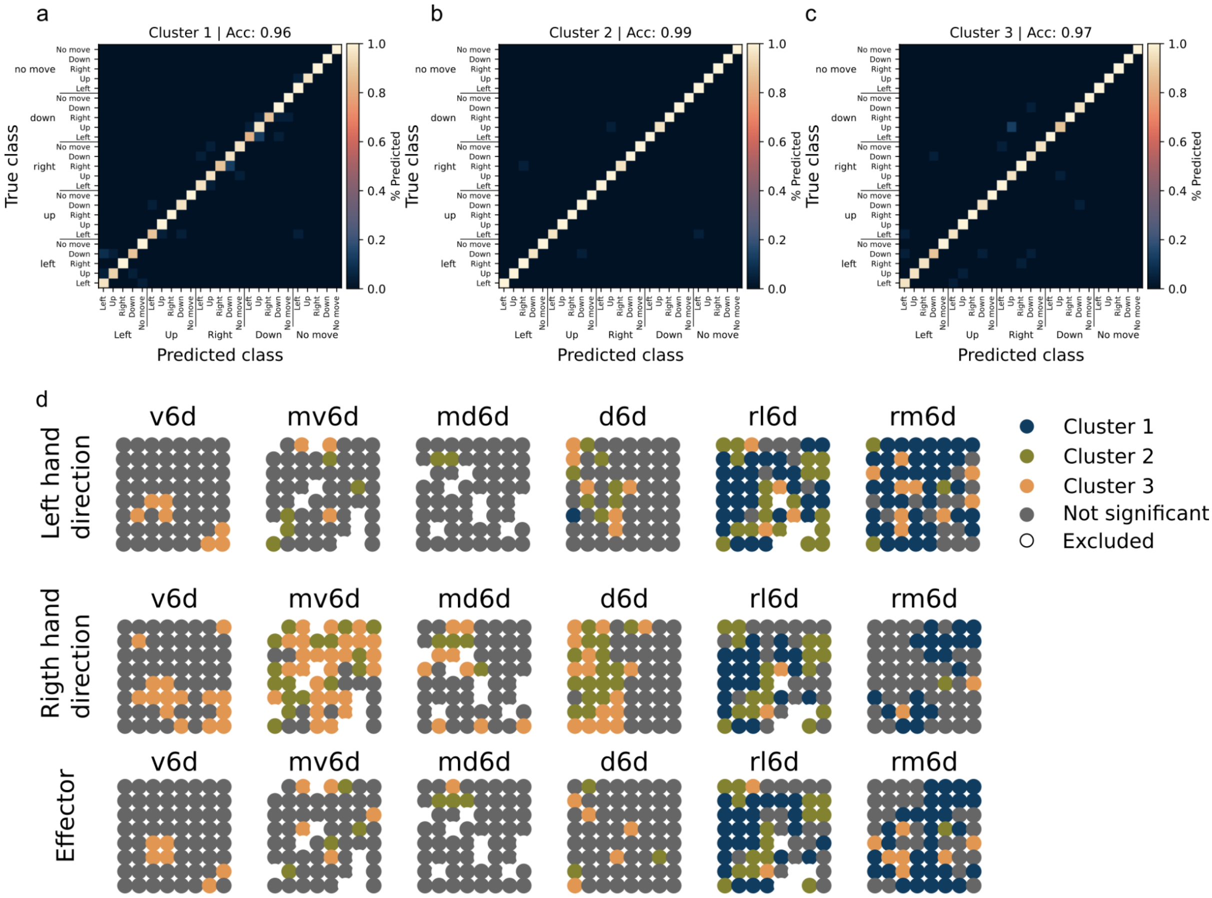


**sFig.3 | Spatial distribution of individual feature prediction**. **a-c**, Decoding performance using all electrodes per cluster. **d,** Spatial distribution of single feature predictions per cluster. Top row: left-hand direction, middle row: right hand direction, bottom row: effector engagement. Grey dots were non-significant electrodes, white dots are excluded because no spikes were recorded during the trials.

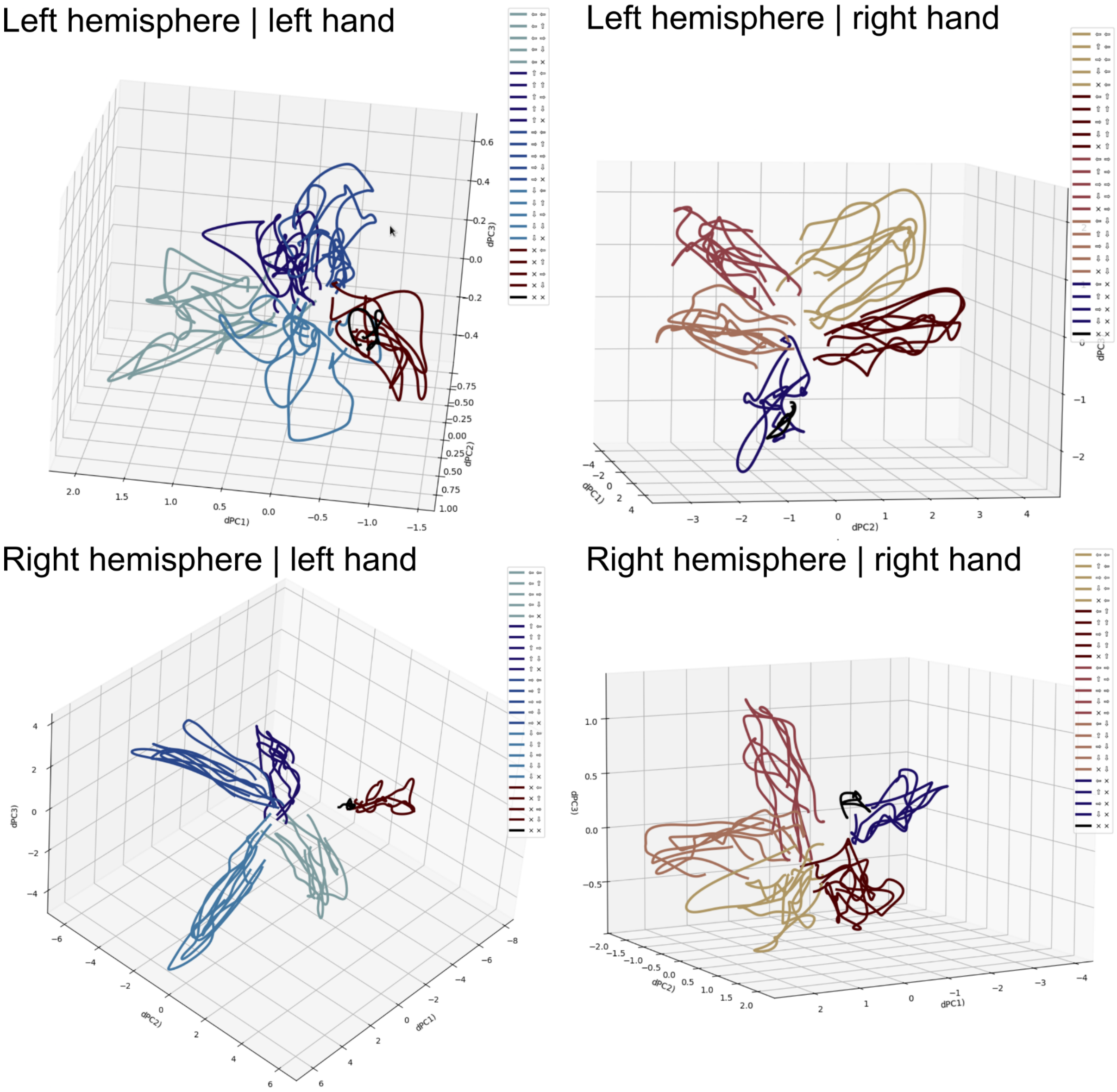



**sFig.4 | 3D representation of hemispheric dPCA.** First three dPCs for dPCA applied to the left and right hemisphere, split into left and right-hand marginalizations. All four conditions show, in varying degrees, a flower-like pattern. Each figure is manually rotated to optimally visualize the separation between the conditions.
